# Morphology-driven structural dynamics determines batoid swimming gait

**DOI:** 10.64898/2026.12.10.773081

**Authors:** Bart Boom, Andrew Schulz, John Michael Racy, Adam P. Summers, Ed Habtour, Megan L. Vandenberg

**Author notes:** **Co-corresponding authors:** Bart Boom and Megan L. Vandenberg, 620 University Road, 98250 WA Friday Harbor, USA, &.

## Abstract

Batoids, skates and rays, have evolved large flexible fins that are their primary propulsion surfaces. This has inspired many engineered devices replicating their flapping flight but are unable to rival batoid performance. Pectoral fin shape and swimming gait are highly varied among batoids forming a spectrum from round to diamond, and motions are classified in two divergent gaits: undulatory and oscillatory. The divergence between swimming gait is empirically correlated with morphology, but the mechanical link between the form-function connection is less understood. Here, we provide a deterministic approach for relating the swimming gates directly to their fin shapes by mathematically decomposing their gates into deflection mode shapes. We examined 26 batoid species and extract their fin morphologies from images and radiographs. We simplified fin morphology to 2D shell models and used finite element modeling to compute the natural frequencies and mode shapes. We quantify the wavenumbers of standing modes and show that the modal bases of undulatory batoids enable higher wavenumbers where oscillatory batoids are restricted to low wavenumbers. Our findings show that oscillatory batoids are more energy efficient at flapping and that higher wavenumber batoids. We show that the low-order modal basis of the two-dimensional fin shape can explain the functional relationship between shape and swimming gait. Using our newfound understanding of this modal basis of fin structures, it is possible to design bio-inspired structures that provide more energetic efficiency actuation for desired gaits.

## Introduction

A fish’s shape predicts how they swim, elongated eel-like animals undulate their whole body, while stiffer stouter fishes may only oscillate their tail [1]. Skates and rays (batoids), a group of dorso-ventrally compressed Condrichthyans, rely on their pectoral fins rather than their body for locomotion [2]. Batoids are distinctive because their pectoral fins make up a very large part of their entire body plan, with ‘fin’ area usually at least double the area of the rest of the body. The large surface area allows for greater stability during swimming and efficient gliding, and is why they are often the biomimetic inspiration for uncrewed underwater vehicles [3, 4]. The shape of the fin and the motion are mimicked by these vehicles, however, the natural response of the flexible fins is not explored instead the motion is forced using many actuators [5]. Harnessing the passive dynamical response of the fin can increase efficiency and reduce the actuation complexity [5, 6]. Modeling the natural response of these large area fins as a pair of flexible plates coupled to a central body allows us to explore the lowest energy modes of the fin morphologies.

The behavior of flat simple geometry plates under a quasi-static and dynamic loading is predictable and well understood analytically, but plates with arbitrary shape and boundary conditions need finite element method (FEM) to be solved [7]. A familiar example of dynamic behavior is when Chladni plates, covered in particles and oscillated with a transverse vibration, create specific geometric patterns that reflect what parts of the plate are doing work [8]. These patterns show up most clearly at natural frequencies and are a function of the shape of the plate and its boundary conditions. Natural frequencies are specific frequencies where the input energy is more efficiently transformed to output amplitude [9]. Different output patterns (mode shapes) correspond to distinct natural frequencies, of which there are an infinite number [9]. The weighted sum of all mode shapes can describe any motion of a structure and each higher order mode shape requires more energy to excite [9]. In the case of a plate in a highly viscously damped environment like in water, only the first few modes are needed to describe the motion [10]. The lowest modes require the least amount of energy to be excited, and this is biologically relevant because it decreases the energy needed for large amplitude output [11]. Harmonic excitation cause simultaneous forward and backward waves and at resonant frequencies these are synced, creating standing waves [12]. However, when damped the standing waves are transformed to traveling waves as energy is lost to the surrounding fluid disproportionally, meaning that either the forward or backward wave has more energy [12, 10, 13]. Thus, vibrating plates in a fluid environment are more efficient in generating thrust when actuated at one of the natural frequencies which amplify the motion. [13, 14, 10].

Batoids are an interesting study group because they have a wide variety of fin shapes and swimming performance [2]. Their fin shape is largely described by two metrics: aspect ratio (AR; i.e., the span length over the chord length), and apex location (AL; i.e., the normalized anterior–posterior position of the most lateral point of the fin relative to the chord length) [15, 16]. Batoids with more than a full wave along their fin as they swim are called undulatory swimmers, while batoids with less than one full wave are called oscillatory swimmers [2]. In batoids large AR is correlated with oscillatory swimming, whereas a small AR is associated with undulatory swimming [15]. These two swimming gaits are also strongly linked to ecology: oscillatory batoids tend to be pelagic and travel long distances, whereas undulatory batoids tend to be benthic and sedentary [17, 18, 19]. Undulatory swimming is more efficient in transitional Reynolds number flows close to the seafloor and is highly maneuverable, allowing the animal to turn in place [20]. Oscillatory swimming is more efficient in inertia-dominated flows in the water column, where large amplitudes increase efficiency [21, 22, 23, 24]. For example, the oscillatory *Mobula afredi* (Reef manta ray, Figure 1A) is a open water swimmer that migrates hundreds of kilometers and has an AR of 2.5 [25]. In contrast, the undulatory *Himantura walga* (dwarf whiptail, Figure 1A) has a much lower AR of 0.95, is bottom-dwelling, and stays in a small, but physically complex area of the reef [26, 27].

**Figure 1:**
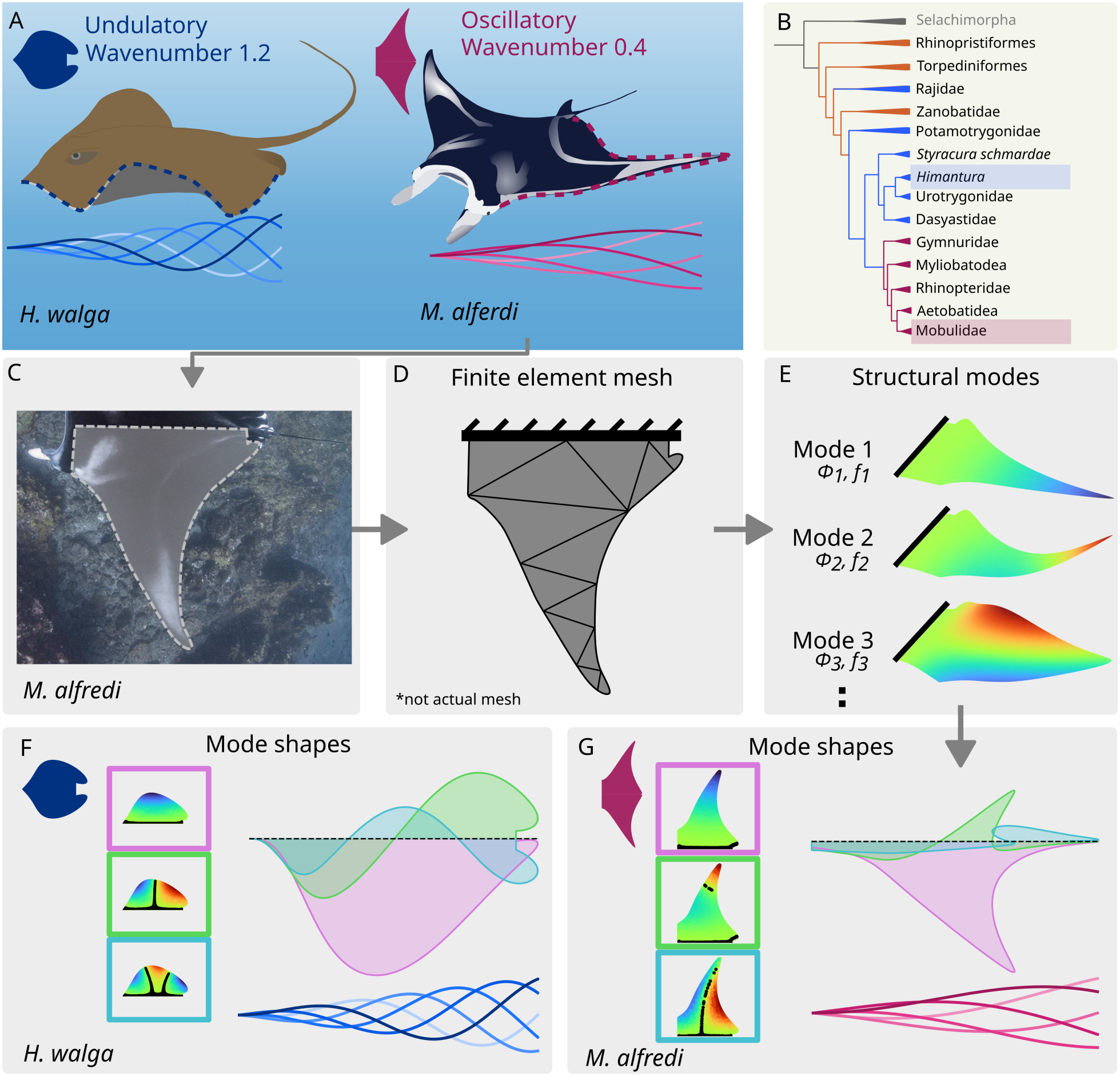
Batoid form-function connections between undulatory and oscillatory locomotion. (A) An example of an undulatory (blue) and an oscillatory (pink) batoid, *H. walga* and *M. alfredi* with wavenumbers of 1.4 and 0.4, respectively. (B) Family phylogeny of batoidea with highlighted locations of *H. walga* and *M. alfredi*. (C) Photograph of *M. alfredi* (image taken by Andy Murch [48]) with overlay of left fin morphology used for finite element meshing in (D). (D) Simplified triangular finite element mesh shell mesh. (E) Structural modes of *M. alfredi* fin defined by frequency (*f)* and mode shape (*ϕ*) for each respective mode. (F) Deflection of fin edge at mode shapes of *H. walga* shown, the first mode is purple, the second mode is green, and the third mode is blue. The undulatory waves forming the 1.4 wavenumber of *H. walga* are shown below in blue. (G) Deflection of fin edge at mode shapes of *M. alfredi* shown, the first mode is purple, the second mode is green, and the third mode is blue. The oscillatory waves forming the 0.4 wavenumber of *M. alfredi* are shown below in pink.

Although batoids show a strong form-function relationship, there is limited mechanistic explanation for why particular fin shapes are associated with certain swimming gaits, and these swimming gaits are phylogenetically split (Figure 1B) [15, 2]. We propose that fin morphology predisposes batoids toward specific swimming gaits by determining which deflections are energetically preferential. We hypothesize that low aspect-ratio fins modes shapes are dominated by chordwise deflection and therefore can produce the multiple waves required for undulatory swimming. In contrast, high aspect-ratio fins should possess low-order modes dominated by spanwise bending, favoring oscillatory motion and limiting the wavenumbers they can achieve.

To investigate these hypothesis we compiled fin outlines for 26 batoid species spanning batoidea and the undulatory-oscillatory continuum (Figure 1A-B) using photographs, radiographs, and stained specimens (Figure 1C). We began by using the morphology to compare undulating and oscillatory swimmers across the phylogeny and created a morphospace of aspect ratio and apex location. From these unique morphologies we built 2D meshes of their profiles (Figure 1D) and used FEM to examine their natural frequencies and mode shapes (Figure 1E). For each resulting mode, we measured wavenumber along the fin edge to compare the locomotion types to shape (Figure 1F-G). We found that the modal basis of the first three modes can describe the observed motion of the modeled batoid fin. Here, oscillatory batoids do not exhibit the ability to create high wavenumbers but undulatory batoids do. Understanding this form-function connection of fin morphology with dynamic mode shapes and frequency can help guide future bio-inspired fins where morphology provides physical intelligence through fin design.

## Methods

### Specimen selection and fin geometry for finite element models

We compiled a dataset of 26 batoid species across seven families from X-rays, photographs, and cleared-and-stained specimens available from literature and biological databases including; the California Academy of Sciences (CAS), the University of Michigan Museum of Zoology (UMMZ), and the Smithsonian National Museum of Natural History (USNM) (Table 1). We aimed to include a large range of species across batoidea (Figure 2) resulting in a substantial range of morphologies and habitats.

**Figure 2:**
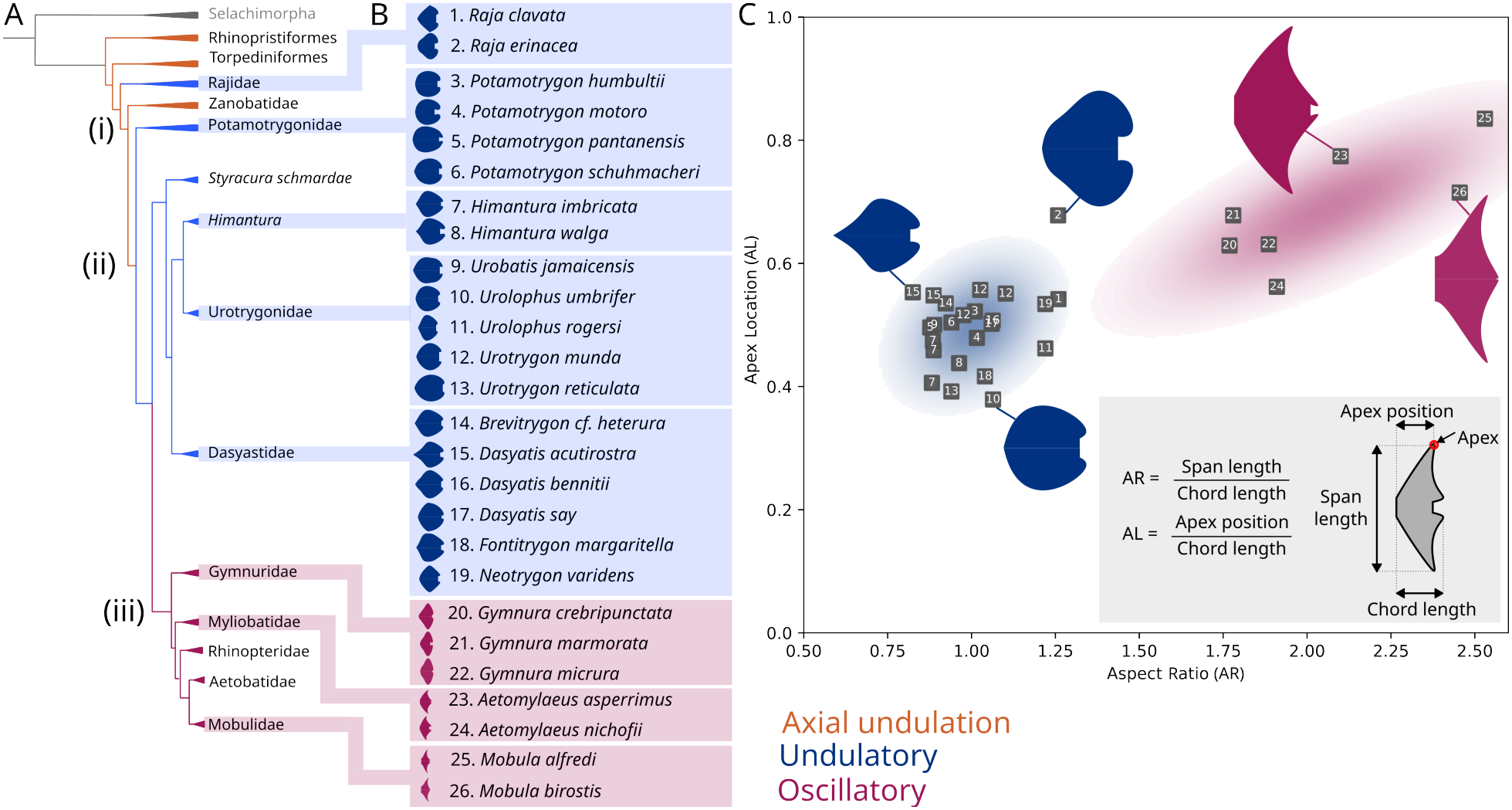
Phylogeny and morphospace of batoid pectoral fin variables. (A) Phylogeny of batoidea split with selachimorpha as the outgroup. Phylogeny from Lòpez-Romero et al. (2025) [28]. The phylogeny is colored by the majority of the swimming gait of each family. Axial undulation in orange, pectoral fin undulation in blue and pectoral fin oscillation in pink. (i) shows the split including all Myliobatiformes, (ii) includes the suborder Myliobatoidei and (iii) is the split between undulation and oscillation within Myliobatoidei. (B) shows the 26 species in this study highlighted in blue and pink corresponding to their swimming gait. (C) Morphospace of aspect ratio (AR) versus apex location (AL) showing clustering of undulatory batoids at lower aspect ratio and intermediate apex locations with oscillatory batoids clustering in higher aspect ratios. Here AR is defined as the span length over the chord length and AL is the Apex position over the chord length. The species are numbered in B to correspond to numbers in morphospace.

**Table 1:** Pectoral fin morphology and swimming mode of batoid specimens. Data type, aspect ratio, and apex locations of different batoid species measured in this paper. Cleared and stained specimens are indicated by “stained”. Wavenumbers reported are from previous citations or part of this study. For wavenumbers that are approximated and not directly reported ~ is used to indicate an approximation. Specimen sources and catalog numbers are listed in Supplementary Table 1.

| **Species** | **Source** | **Data Type** | **Aspect Ratio** | **Apex Location** | **Swimming Mode** | **Wavenumber** | **Citation** |
|---|---|---|---|---|---|---|---|
| *1. Raja clavata* | Liturature[43] | Stained | 1.259 | 0.542 | Undulatory | ∼1.2 | [44] |
| *2. Raja erinacea* | FHL | Stained | 1.258 | 0.678 | Undulatory | ∼0.9 (inferred from *Raja eglanteria*) | [2] |
| *3. Potamotrygon humboldtii* | UMMZ 173475 | X-ray | 1.01 | 0.522 | Undulatory | ∼1.4 | — |
| *4. Potamotrygon motoro* | UMMZ 211263 | X-ray | 1.016 | 0.479 | Undulatory | ∼1.4 | — |
| *5. Potamotrygon pantanensis* | UMMZ 204432 | X-ray | 0.877 | 0.496 | Undulatory | ∼1.4 | — |
| *6. Potamotrygon schuhmacheri* | UMMZ 181767 | X-ray | 0.94 | 0.504 | Undulatory | — | — |
| *7. Himantura imbricata* | UMMZ 219256 | X-ray | 0.885 | 0.474 | Undulatory | — | — |
| *7. Himantura imbricata* | UMMZ 220279b | X-ray | 0.887 | 0.459 | Undulatory | — | — |
| *7. Himantura imbricata* | UMMZ 227333 | X-ray | 0.882 | 0.406 | Undulatory | — | — |
| *8. Himantura walga* | UMMZ 191252a | X-ray | 0.963 | 0.438 | Undulatory | — | — |
| *9. Urobatis jamaicensis* | UMMZ 1742226b | X-ray | 0.889 | 0.5 | Undulatory | — | — |
| *10. Urolophus umbrifer* | CAS SU 2948 | X-ray | 1.064 | 0.379 | Undulatory | — | — |
| *11. Urolophus rogersi* | CAS SU 11700 | X-ray | 1.22 | 0.462 | Undulatory | — | — |
| *12. Urotrygon munda* | USNM 367171a | X-ray | 1.026 | 0.557 | Undulatory | — | — |
| *12. Urotrygon munda* | USNM 367171b | X-ray | 0.976 | 0.516 | Undulatory | — | — |
| *12. Urotrygon munda* | USNM 367171c | X-ray | 1.102 | 0.551 | Undulatory | — | — |
| *13. Urotrygon reticulata* | USNM 321478 | X-ray | 0.940 | 0.392 | Undulatory | — | — |
| *14. Brevitrygon* cf. *heterura* | UMMZ 219872 | X-ray | 0.923 | 0.535 | Undulatory | — | — |
| *15. Dasyatis acutirostra* | USNM 222557a | X-ray | 0.825 | 0.553 | Undulatory | — | — |
| *15. Dasyatis acutirostra* | USNM 222557b | X-ray | 0.887 | 0.548 | Undulatory | — | — |
| *16. Dasyatis bennetii* | UMMZ 225525 | X-ray | 1.063 | 0.507 | Undulatory | ∼1.3 (inferred from *Dasyatis sabina*) | — |
| *17. Dasyatis say* | UMMZ 147790 | X-ray | 1.06 | 0.502 | Undulatory | 1.28 | [2] |
| *18. Fontitrygon margaritella* | CAS SU 2949 | X-ray | 1.04 | 0.4166 | Undulatory | — | — |
| *19. Neotrygon varidens* | UMMZ 219655 | X-ray | 1.22 | 0.534 | Undulatory | ∼1.1 | [45] |
| *20. Gymnura crebripunctata* | CAS SU 11587 | X-ray | 1.769 | 0.629 | Oscillatory | ∼0.6 (inferred from *Gymnura micrura*) | [2] |
| *21. Gymnura marmorata* | FHL | Stained | 1.78 | 0.678 | Oscillatory | ∼0.6 (inferred from *Gymnura micrura*) | [2] |
| *22. Gymnura micrura* | FHL | X-ray | 1.886 | 0.631 | Oscillatory | 0.6 | [2] |
| *23. Aetomylaeus asperrimus* | CAS SU 11895 | X-ray | 2.1 | 0.774 | Oscillatory | ∼0.6 | — |
| *24. Aetomylaeus nichofii* | CAS | X-ray | 1.91 | 0.562 | Oscillatory | ∼0.4 | [46, 47] |
| *25. Mobula alfredi* | sharkandrays.com | Photograph | 2.455 | 0.715 | Oscillatory | ∼0.4 (inferred from *Mobula birostris*) | [24] |
| *26. Mobula birostris* | divekeylargo.net | Photograph | 2.53 | 0.835 | Oscillatory | 0.4 | [24] |

We used the time-calibrated phylogeny from López-Romero et al. to show the phylogenetic diversity of sampling and swimming gait [28]. For visual clarity, we collapsed clades to the family level where in agreement with taxonomic definitions in Eschmeyer’s Catalog of Fishes [29]. Phylogeny is intended only to show taxonomic relationships and thus we do not include a time bar nor branch lengths.

To quantify the morphology we used two metrics, aspect ratio and apex location, identified by the principle component analysis of fin morphologies by Martinez et al. and Franklin et al. [16, 15]. Aspect ratio (AR) is defined as the span length over the chord length, and the apex location (AL) is the lateral-most point of the fin over the chord length (Figure 2, Table 1). The gross fin morphologies are extracted using landmarks from FIJI and fitting Bezier curves to those point in python [30]. The resulting Bezier curves were scaled to a standardized base length of 100 mm. There are limited previously published data available for wavenumber, for those reported in literature we added the wavenumbers found with the citations in Table 1. In cases where we could find a clear video of the species swimming, we calculated wavenumber and reported the video citation instead. Where neither could be found we inferred wavenumbers from other species within the same genera. Wavenumber is only used to classify the batoids into undulatory or oscillatory and for comparison against simulation generated wavenumbers.

### Statistical morphology evaluation

To quantify whether morphological differences between swimming gaits are associated with aspect ratio and apex location, a multivariate analysis of variance (MANOVA) was performed. This approach tested whether the joint distribution of the morphological variables differs between locomotion gaits. Statistical significance was evaluated using Wilks’ lambda [31]. In addition to the multivariate effect, uni-variate effects were assessed separately using independent two-sample t-tests to identify which features contributed most to the group differences.

### Theoretical and computational framework

Mode shapes define the structural deflection of fins at a resonance, a single mode produces a standing wave. In transient or multi-frequency excitation, closely spaced modes with a finite phase lag can be combined to form traveling waves along the fin. The linear deflection of an isotropic plate is fully described as the weighted sum of all mode shapes;

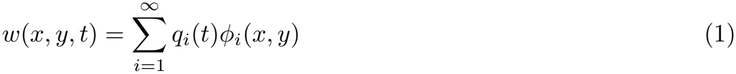

Where *w* is the deflection at location (*x, y*) at time *t*. Φ*_i_* is the mode shape of mode *i* and, *q_i_* is a weighting coefficient that determines the temporal contribution of mode *i*. Due to submersion in fluid, modes with a higher natural frequency experience more viscous damping. Therefore, the contribution of higher order modes decline and we focused on the first three modes [32]. To simplify the dynamics and to understand the dominant factors of the morphology on mode shapes, we focused on the first three linear modes, as shown to be sufficient by Hoover et al. [10]. This assumption means we neglect the nonlinearities of large deflections and fluid structure interactions and focus on the first three natural frequencies.

### Finite element method for modal analysis fin shapes

Finite element analysis (FEA) was performed using CALCULIX (v2.22) and Paradiso as the solver to explore the natural frequencies and mode shapes of the 26 batoid fins [33]. The fins were modeled as a second order, six node Mindlin–Reissner triangular shell (S6) with a consistent thickness of 3 mm generated in PrePoMax v2.3.9 [34]. We used an equivalent material stiffness of 20 MPa based on the fin stiffness of a long nose skate [35]. This stiffness value was assigned to all batoid fins to isolate morphological adaptations. This value is to our knowledge the only relevant measurement available in the literature. The absolute stiffness gets normalized out of the results. The density was chosen to be 1.1 g/cm^3^, the density of muscle and cartilage [36]. We do not claim to accurately model the batoid fin structure, since we are focusing on shape alone much of these values are normalized in the results. The boundary conditions are clamped on the body edge of the fin and free on all the other fin edges. Mesh convergence study was performed using the the Grid Convergence Index (GCI), showing that the final mesh had less than 1% of mesh error, for more details see the Supplement. To make sure the model is accurate we performed experimental validation on six representative models for more details see see the Supplement.

### Mode shapes and wavenumber

For the first three modes, we determined the major direction of bending using the displacement across the fin and the node lines. Increased displacement to the lateral edge of the fin indicated spanwise bending, whereas increased displacement to the anterior or posterior portions of the fin indicated chordwise bending (Figure 3).

**Figure 3:**
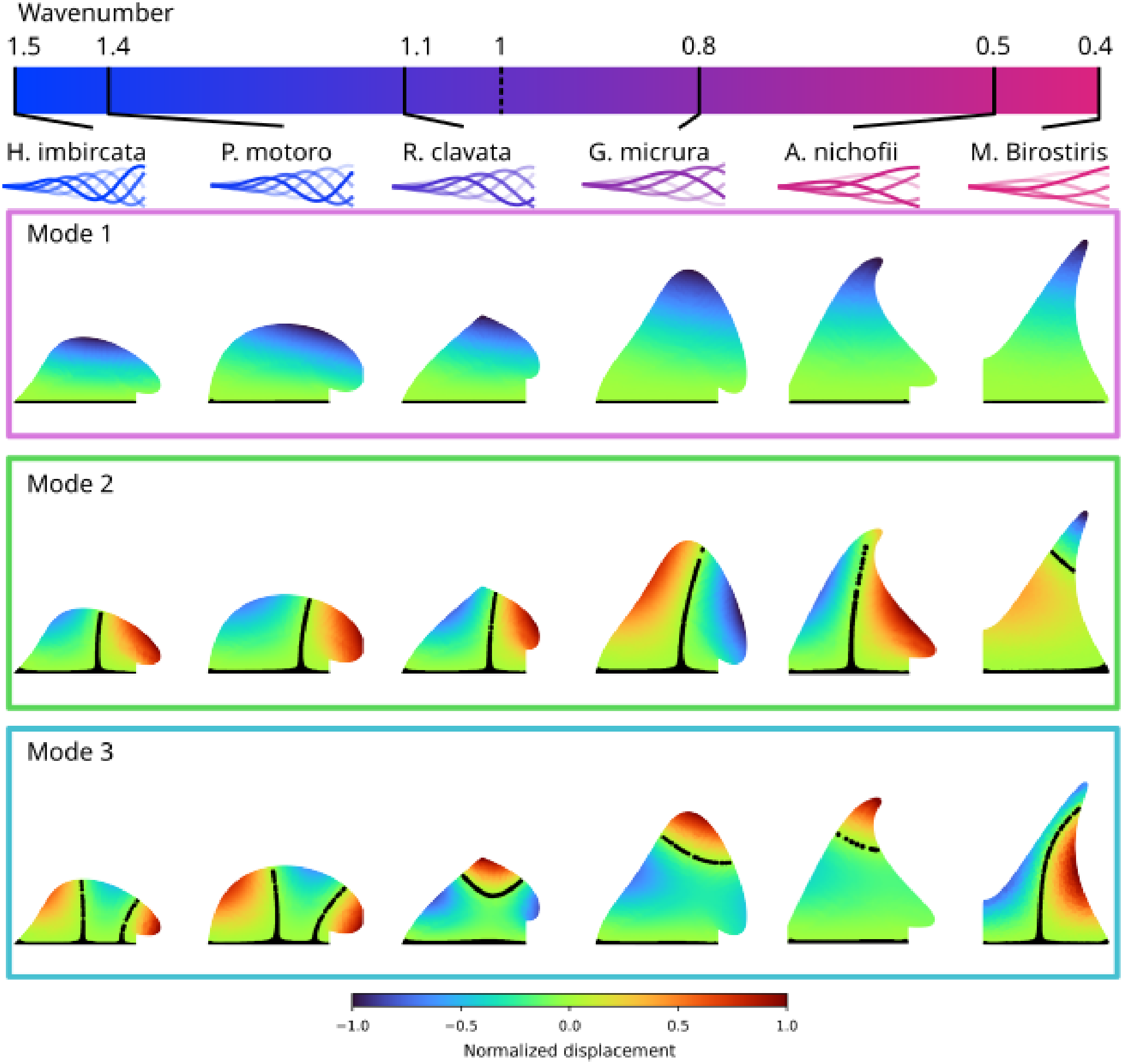
Wavenumber and mode shapes of undulatory and oscillatory batoids. (A) Wavenumber continuum from undulatory to oscillatory with six representative batoid species. (B) The first three normalized mode shapes of the representative six batoid species. Here, amplitude is normalized from −1 to 1 of all modes individually to show the patterns clearly, indicated by the color bar below. Lower aspect ratio batoids have more node lines along the span direction creating higher wavenumbers on the fin edge. *M. birostris* has a large aspect ratio and the second mode is span wise mode instead of a twisting mode, unlike other high aspect ratio batoids.

**Figure 4:**
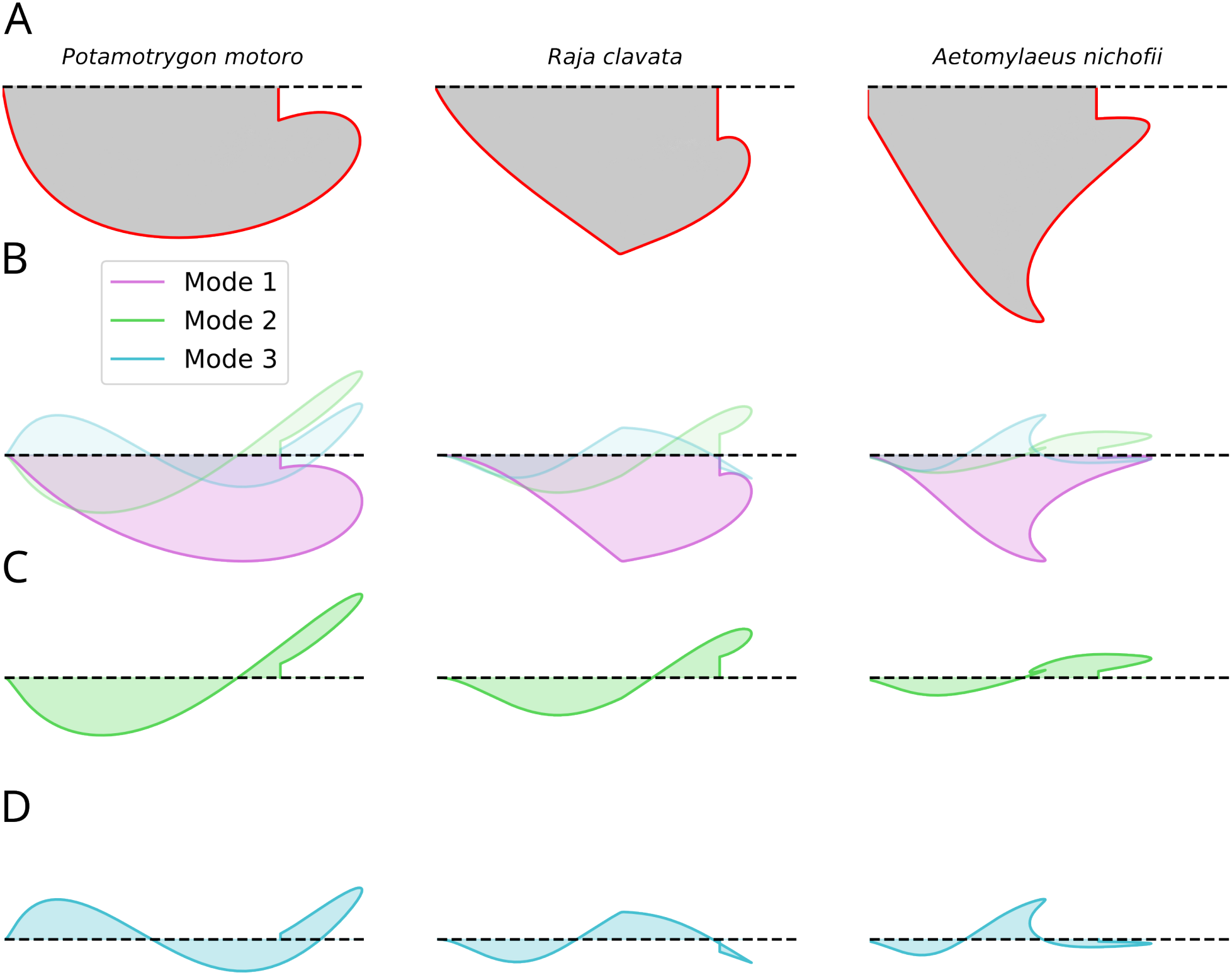
Fin edge motion dictated by mode shape for three batoid species. (A) Schematic of three batoid fins with red outline showing the fin edge. (B) Chord direction bending for the first mode for each species with the next two modes overlayed. (C) The shape of the fin edge for the second mode, and (D) the shape of the fin edge for the third mode. In this figure here we scale amplitude of the modes on the required strain energy, with mode 1 amplitude being equal amplitude between the batoids.

To determine the wavenumber (*λ*) of a mode, we determine the distance between zero crossings of the fin edge with the xy plane (d, mm) as the half wave length. Subsequently, the wavenumber is fin chord length (*L*_chord_, mm) divided by the full theoretical wavelength [2]. So the wavenumber is defined as;

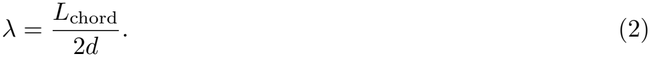

If there is only a single zero crossing the distance from the front of the fin to the first crossing is chosen.

### Deflection energy

The energy to deflect the different fin shapes is dependent on the mode shape. The amount of energy the muscle needs to provide to deflect the fin to create a certain mode shape can be approximated by calculating the total strain energy in the fin at that deflection. The total strain energy of mode i (*U_i_*) is a function of the stiffness matrix and the shape and is defined as;

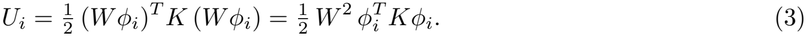

Here, *W* is a scaling factor for the mode shape and, *K* is the stiffness matrix.

To keep the analysis consistent, we chose to scale each mode with (*W)* to get an amplitude of 20% of the span length, taken as an average of disk width amplitudes found by Rosenberger et al. [2]. This normalization creates a fair comparison between high and low aspect ratio batoids where for large aspect ratio batoids less curvature needed to reach the same absolute amplitude. To normalize the energy of the modes we use the flexural stiffness(D). Flexural stiffness of the shell is defined as:

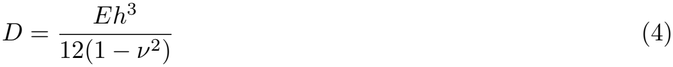

Where *E* is the Young’s modulus, *h* the shell thickness and *ν* the Poisson’s ratio. By using, *U/D*, we get a dimensionless unit to compare the batoids. This approach is an approximation of only the structural cost without considering muscle efficiency or actuation location.

## Results

### Morphospace of undulatory and oscillatory swimming

Myliobatiformes, Figure 2A(i), include the axial undulators (caudle fin swimming) Zanobatidae, and the rest of the families fall into two groups, either undulators or oscillators. Within the Myliobatiformes, the suborder Myliobatoidei contains all but the Zanobatidae (Figure 2A(ii)). Myliobatoidei are split strongly between undulation and oscillation with oscillatory batoids being constrained to a single clade (Figure 2A(iii)). The morphospace defined by apex location and aspect ratio shows a large separation between undulatory and oscillatory swimmers, separated by both variables (Figure 2). We found a significant effects between aspect ratio and apex location and swimming gait (MANOVA; Wilks’ *λ* = 0.0275, p ¡ 0.001). Follow-up uni-variate tests showed that both aspect ratio (*p <* 10*^−^*^14^) and apex location (*p <* 10*^−^*^7^) differ significantly between groups, with aspect ratio exhibiting the strongest separation. However, no batoids in our dataset fall between aspect ratios of 1.24 to 1.77, creating the large separation and it is important to note that there are likely other species with these morphologies not included in our study Figure 2). The sampled species from Rajidae fall on the edge of the undulatory distribution with both having higher aspect ratios of 1.26 and in the case of *Raja erinacea* an apex location far along the body compared to the other undulatory Myliobatidae. Despite the separation between the two swimming gaits with respect to aspect ratio, we see that apex location overlaps between the undulators and oscillators.

### Mode shape

Across all 26 species, the first mode is consistently characterized as spanwise deflection (Table 2). The second mode is predominantly chordwise twisting, with the only exception: in both *Mobula* species who have the highest aspect ratios in the dataset (around 2.5 for both). For the *Mobulas*, the chordwise twisting mode appears as the third mode rather than the second, reflecting a shift in modal ordering (Figure 3). The largest differences between oscillatory and undulatory batoids emerge in the third mode. Undulatory species exhibit two nodes that run from the base of the fin to the fin edge for batoids with AR ≲ 1, which create more than a full wave along the fin (e.g. *Potamotrygon motoro* Figure 3). However, for the higher aspect ratio batoids with 1.1 ≲ AR ≲ 1.5 this transitions to a cupping mode (e.g. *Raja clavata* Figure 3). While for oscillating batoids this cupping modes transitions to a spanwise bending for 1.75 ≲ AR ≲ 2 (e.g. *Gymnura micrura* Figure 3). At even higher aspect ratios the ≳ 2.5 the second mode becomes predominantly spanwise bending and the third mode becomes chordwise twisting(e.g. *Mobula* Figure 3).

**Table 2:** Deflection modes across batoid species. For each mode, *λ* is the wave number and *U/D* is the strain energy normalized by flexural rigidity (peak deflection = 20% of span). light gray = spanwise, dark grey = chordwise.

|  | **Mode 1** |  | **Mode 2** |  | **Mode 3** |  |
| **Species** | *λ* | *U/D* | *λ* | *U/D* | *λ* | *U/D* |
|---|---|---|---|---|---|---|
| 1. *Raja clavata* | 0.00 | 0.07 | 0.51 | 0.33 | 0.96 | 1.03 |
| 2. *Raja erinacea* | 0.00 | 0.06 | 0.49 | 0.28 | 0.93 | 0.98 |
| 3. *Potamotrygon humboldtii* | 0.00 | 0.09 | 0.58 | 0.25 | 1.07 | 0.53 |
| 4. *Potamotrygon motoro* | 0.00 | 0.08 | 0.53 | 0.13 | 1.00 | 0.35 |
| 5. *Potamotrygon pantanensis* | 0.00 | 0.10 | 0.68 | 0.27 | 1.21 | 0.43 |
| 6. *Potamotrygon schuhmacheri* | 0.00 | 0.10 | 0.61 | 0.27 | 1.17 | 0.54 |
| 7. *Himantura imbricata* | 0.00 | 0.09 | 0.62 | 0.18 | 1.18 | 0.27 |
| 8. *Himantura walga* | 0.00 | 0.09 | 0.68 | 0.39 | 1.25 | 0.85 |
| 9. *Urobatis jamaicensis* | 0.00 | 0.11 | 0.64 | 0.26 | 1.22 | 0.50 |
| 10. *Urolophus umbrifer* | 0.00 | 0.10 | 0.61 | 0.31 | 1.12 | 0.65 |
| 11. *Urolophus rogersi* | 0.00 | 0.07 | 0.55 | 0.38 | 0.92 | 1.26 |
| 12. *Urotrygon munda* | 0.00 | 0.08 | 0.57 | 0.31 | 1.08 | 0.70 |
| 13. *Urotrygon reticulata* | 0.00 | 0.10 | 0.61 | 0.31 | 1.12 | 0.65 |
| 14. *Brevitrygon* cf. *heterura* | 0.00 | 0.09 | 0.67 | 0.37 | 1.24 | 0.80 |
| 15. *Dasyatis acutirostra* | 0.00 | 0.09 | 0.63 | 0.29 | 1.37 | 0.51 |
| 16. *Dasyatis bennetii* | 0.00 | 0.09 | 0.63 | 0.41 | 1.19 | 1.01 |
| 17. *Dasyatis say* | 0.00 | 0.09 | 0.62 | 0.39 | 1.08 | 1.14 |
| 18. *Fontitrygon margaritella* | 0.00 | 0.09 | 0.64 | 0.35 | 1.15 | 0.61 |
| 19. *Neotrygon varidens* | 0.00 | 0.07 | 0.58 | 0.48 | 0.98 | 1.11 |
| 20. *Gymnura crebripunctata* | 0.00 | 0.05 | 0.41 | 0.40 | 0.71 | 0.82 |
| 21. *Gymnura marmorata* | 0.00 | 0.05 | 0.43 | 0.59 | 0.76 | 0.66 |
| 22. *Gymnura micrura* | 0.00 | 0.05 | 0.41 | 0.64 | 0.68 | 0.68 |
| 23. *Aetomylaeus asperrimus* | 0.00 | 0.04 | 0.54 | 0.24 | 0.35 | 1.18 |
| 24. *Aetomylaeus nichofii* | 0.00 | 0.04 | 0.44 | 0.79 | 0.66 | 0.27 |
| 25. *Mobula alfredi* | 0.00 | 0.03 | 0.55 | 0.17 | 0.30 | 1.78 |
| 26. *Mobula birostris* | 0.00 | 0.03 | 0.54 | 0.18 | 0.27 | 1.68 |

### Wave dynamics

The first mode of all 26 species is purely spanwise deflection, thus the wavenumber is 0 (Table 2). The node line for the first mode appears along the clamped edge, therefore it does not influence wavenumber. All species have one node line along the fin present in the second mode (Figures S3-S7). The second mode for the two *Mobula* species has a wavenumber of 0.55 despite being categorized as predominantly spanwise bending. Because there is a slight twisting motion, while the fin tip oscillates which create the spanwise bending (Table 2, Figures 3 and S7). In the third mode wavenumber is inversely proportional to aspect ratio. Having a lower aspect ratio results in a higher wavenumber on the fin edge as seen in with the undulatory batoids having wavenumbers mostly between 1-1.3 as high aspect ratio oscillatory batoids are much lower at 0.3-0.7 (Table 2 Figure 5). For all batoids except the extreme AR ≳ 2 (e.g. *Mobula* species and *Aetomylaeus asperrimus*) the third mode generates the highest wavenumber (Table 2).

**Figure 5:**
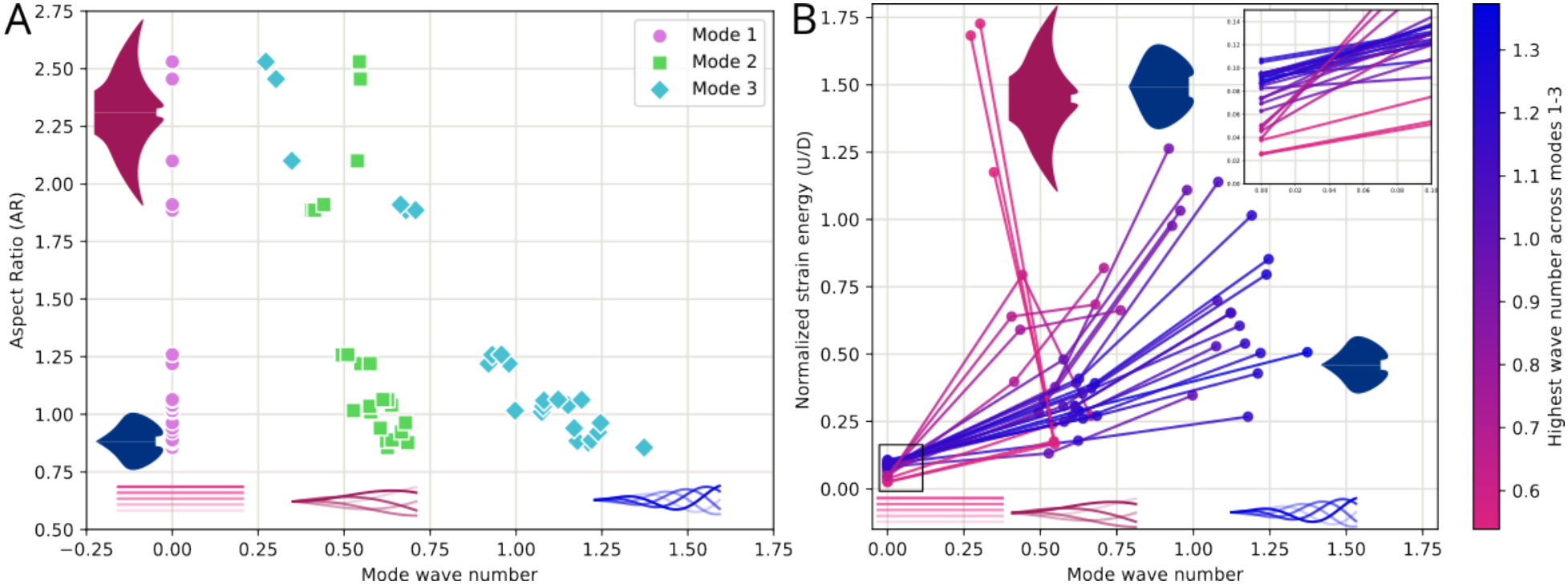
Wavenumber energy of different batoid species. (A) Mode wavenumber versus aspect ratio showing different clusters of undulatory and oscillatory batoids. The oscillatory batoids switch mode (between 2 and 3) with increasing wavenumber. (B) Normalized strain energy (*U/D*) versus mode wavenumber with color-map indicating highest wave numbers across the three modes. Oscillatory batoids have highest energy output from lower wavenumbers where as undulatory batoids have highest energy output from higher wavenumbers.

### Strain energy

Rigidity normalized strain energy shows the difference in energy expenditure to deflect the fin relative to wavenumber (Figure 5). This was normalized by making the modes amplitude 20% of the span length. Oscillatory batoids with low wavenumbers are more efficient at exciting the first mode (0.03-0.05) compared to undulatory batoids (0.06-0.11) even with normalization fin amplitude. We see that the *Mobula alfredi* and *Mobula birostis* have great efficiency in reaching their second bending mode (0.17 and 0.18, respectively) with a wavenumber of 0.55, but require ten times the energy to excite the third mode (1.78 and 1.68, respectively) (Table 2).

Undulatory batoids with high wavenumbers have less of a penalty reaching higher wavenumbers. For example, *Himantura imbricata* requires a strain energy of 0.18 to excite the second mode, and only 0.27 to excite the third (Table 2). We see a consistent trend in higher aspect batoid having worse energy requirements for reaching higher wavenumbers (Figure 5). Even higher aspect ratio undulators significantly increase the energy requirements to activate the third mode, with *Urolophus rogersi* requiring 3.3 times more (Table 2).

## Discussion

### Shape dictates locomotion

For nearly half a century we have known that the planform shape of a batoid fish predicts whether it is an oscillator or an undulator; and our data suggest the reason lies in the dynamic behavior of the shape [37, 15]. We found that a close examination of the first three mode diagrams has a lot to tell us about batoid locomotion. The first mode is capturing a spanwise flapping motion, and the larger high displacement area in undulatory rays creates lateral thrust that could contribute to maneuverability. Undulatory stingrays are famously agile, using their tight turning radius to avoid predation [38]. The second dynamic mode is largely orthogonal to the first and carries information about chordwise movement. The third mode is complex and captures cupping and twisting movements that nicely predict the wave number during routine swimming. Counting the number of nodes (in black) along the edge of the wing separates the oscillators from undulators and also manta from the others (Figure S3–S7). In fins with aspect ratios ≲ 1, the third mode contains two chordwise node lines creating wavenumbers higher than 1. For intermediate aspect ratios (AR *≈* 1.1-1.9) the third mode instead creates cupping where the wave is confined to the edge of the fin. This adds deflection without adding a full chordwise node line. When aspect ratio is ≳ 2, the third mode becomes spanwise bending, so the fin is restricted to flapping with spanwise flexion limiting the wavenumber to below 0.55. These three regimes correspond closely to previously described locomotor categories. Rosenberger et al. noted that the boundaries between undulatory, intermediate, and oscillatory swimming have been drawn on wavenumber alone, and called for categories grounded in biomechanical relevance [2]. Our results suggest that transitions in the third-mode are dependent on aspect ratio, providing a structural explanation for where these boundaries fall.

### Aspect ratio and wavenumber

The energy needed to deflect the fin determines the feasibility of exciting a dynamic mode Figure 5. Recruiting each higher mode carries a coupled energetic cost. Aspect ratio changes the motion of the fin created by each mode, and the spacing of the modes determines the energy required to excite them. For high aspect ratio oscillators, the first bending mode has a lower energetic cost than for low aspect ratio undulators because less strain is required to bend a long, tapered shape. This mode produces large heaving motions at the fin tip, which is the greatest thrust generating region of a manta ray’s fin [24]. For oscillatory rays, the jump from spanwise bending to chordwise twisting requires a large amount of additional energy. For instance, *Aetomylaeus nichofii* requires 20*×* more energy between bending mode 1 and chordwise twisting mode 2 and *Mobula alfredi* requires 10*×* the amount of energy between bending mode 2 to chordwise twisting mode 3. There is a smaller energy increase in undulatory rays transitioning from bending to chordwise motion; with an average of four times more energy needed. The increase to 3rd mode (which is the second chordwise mode) requires less energy for the batoids with full node lines (*≈* 3*×* more) and more energy (*≈* 5*×* more) for the batoids with cupping modes. In a fluid environment with external viscous damping, modes become coupled and closer spaced modes are easier to simultaneously excite [9]. For the undulatory batoids, the two chordwise bending modes are closer (modes 2 and 3) and can be combined more efficiently, creating traveling waves along the fin [12, 10].

### Morphological adaptations

The morphospace has a significant split in fin morphology among stingrays (Myliobatiformes) that can be explained by swimming gait (Figure 2C). Undulatory and oscillatory batoids differ in aspect ratio, and oscillatory batoids usually have the apex of their fin positioned more posteriorly (Figure 2C). This positioning is hydrodynamically beneficial creating higher stall angles of the fins while gliding [39]. The higher stall angles are not needed for bottom dwelling undulators but will be beneficial for the giant oceanic manta ray (*Mobula birostris*) who performs loops and rolls at high angles of attack [39].

The muscle distribution and attachment locations of the pectoral fin determine where batoids can excite their fins. Oscillatory batoids concentrate their muscle mass closer to the leading edge, whereas undulatory batoids have their muscle mass evenly distributed over the chord [40]. This results in oscillatory batoids having a thicker leading edge with decreasing thickness chordwise allowing them to actuate the twisting modes that create the lower ( 0.5) wavenumbers. Whereas, undulatory batoids spread their muscle mass more evenly along the anterior-posterior axis of the fin, and it decreases towards all the fin edges creating larger flexibility. The muscular differences show that oscillating batoids are more focused on exciting the twisting mode and the undulatory batoids are able to excite both chordwise modes by having increased muscle along the chord.

However, batoids have more complicated geometries and structures than flat plates. Their skeleton is complex and consists of short calcified cartilage elements that radiate out to the edge of the fin [15]. In most undulatory batoids the rays of radial elements (fin rays) lie adjacent to one another with only soft tissue in between. Conversely, oscillatory batoids like myliobatids and gymnurids have cross-bracing that connects the distal ends of radials to the proximal ends of neighboring radials [41]. Cross-bracing will stiffen both chord and spanwise bending. This difference in radial structure makes undulatory batoids more flexible in the chordwise direction and thus lowers chordwise natural frequencies, whereas oscillatory batoids are relatively stiffer chordwise reducing chordwise modes less. This added complexity will change the energy needed to excite the modes.

### Applications in flexible propulsors

Current bio-inspired batoid propulsors take advantage of the hydrodynamic effects resulting from differing fin shapes, but they do not adequately exploit the structural effects of the fins. Uncrewed underwater vehicles with large traveling demands, require high efficiency and so we should look to oscillatory batoids for inspiration. However, if precision, station holding or maneuverability is required an undulatory batoid’s shape is preferable. Currently, actuating flexible fins requires either sequentially activated actuators or two degree of freedom shoulders, both of which have high power requirements [5]. Instead, careful selection of the shape and fixed boundary condition could simplify the actuation scheme with the fin passively creating the propulsive waves. This will lower the cost of deflecting the fin structure and allow for a more efficient transfer of energy to the surrounding fluid.

## Conclusion

In this paper we show that the first three natural frequencies create a modal basis able to describe why undulatory batoids can create high wavenumbers and oscillatory batoids can not. We show that the wavenumber of the fin is driven by aspect ratio, which is determined by the dynamic modes, where oscillatory batoid have more spanwise modes and undulatory more chordwise modes. We show that oscillatory batoids are more efficient in creating large flapping amplitudes and undulatory batoids do not pay a high energetic cost to create higher wavenumbers.

## Acknowledgements

We would like to thank all the people who made this study possible by giving us access to data, including the University of Michigan Museum of Zoology, Matt Kolmann, Autumn Magnuson, Devya Hemraj-Naraine, Randal Singer, Hernan Lopez-Fernandez, and Nate Lovejoy.

## Author Contributions

**Conceptualization:** B.B., J.M.R., A.P.S., and E.H. **Methodology:** B.B. **Software:** B.B. **Validation:** B.B. **Formal analysis:** B.B. **Investigation:** B.B. and J.M.R. **Resources:** A.P.S. and E.H. **Data curation:** B.B. **Writing – original draft:** B.B., A.K.S., A.P.S., and M.L.V. **Writing – review & editing:** B.B., A.K.S., A.P.S., J.M.R., E.H. and M.L.V. **Visualization:** B.B., A.K.S., and M.L.V. **Supervision:** M.L.V. **Project administration:** B.B. and M.L.V. **Competing interests:** The authors declare no competing interests. **Data and materials availability:** All data are available in main text, supplementary materials, or online data repository [42].

## Supplemental Material

### Mesh refinement

A mesh sensitivity study is also done on the *A. nichofii* model to see how much mesh accounts for the FE error. Three meshes were computed and the first three natural frequencies were computed. Using Grid convergence index (GCI) which expects the error to go downs as a power law as seen in Figure S1. Calculates an extrapolated ideal value of the natural frequency shown as *h →* 0. Where *h* is the characteristic length and defined as 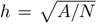, where *A* is the surface are and *N* is the number of elements. The first three natural frequencies are normalized with the extrapolated value and plotted over *h*, Figure S1. Here the course mesh has a mesh error of *≈* 0.4%, medium mesh of *≈* 0.02% and fine mesh of *≈* 0.001% of mesh induced error.

**Figure S1:**
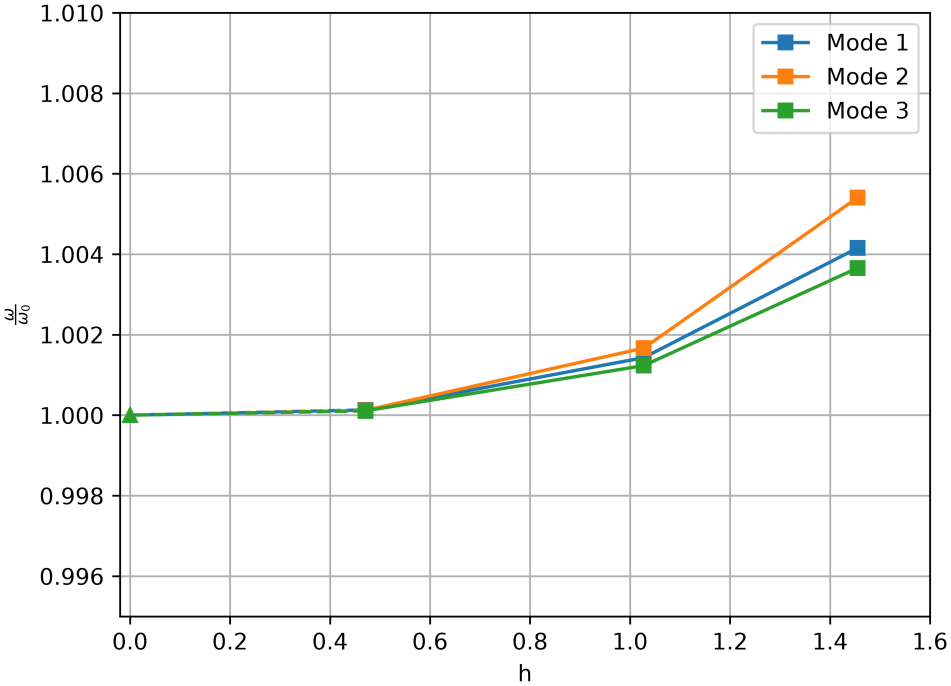
Mesh refinement. First three modes for three mesh sizes shown as squares and an extrapolated final value for an infinitesimally small mesh as a triangle. h is the characteristic mesh size.

### Experimental validation

The finite element model was physically validated using six representative models. The models were laser cut out of acrylic to represent the shell models(Figure S2A). We laser cut full batoid shapes and used a knife edge fixture to pin them along the midline(Figure S2B). Using a DataPhysics V400TL shaker controlled by a DataPhysics 900 series controller in closed loop with a PCB accelerometer (model 356A33). The fin acceleration was measured with a Dytran 3133A3 accelerometer and was mounted off-center from the fin tip(Figure S2). Using a sine sweep from 50 to 2000 hz with a constant acceleration of 5g. Using the transfer function between the two accelerometers a H1 transfer function was created which where the resonance frequencies are estimated using pyEMA [49]. To compare the experimental results with the FE model we changed the material properties in the FE model to acrylic; *E* = 35 GPa, *ν* = 0.35 and *ρ* = 1.15e3 kg/m^3^. Table S1 shows the error between the experimental work and the finite element code.

**Table S1:** Experimental validation. Comparison of Finite element analysis and experimental resonant frequencies

|  | Mode 1 |  |  | Mode 2 |  |  | Mode 3 |  |  |
| Species | FEA [1/s] | Experiment [1/s] | Error [%] | FEA [1/s] | Experiment [1/s] | Error [%] | FEA [1/s] | Experiment [1/s] | Error [%] |
|---|---|---|---|---|---|---|---|---|---|
| *M. birostris* | 52.11 | 51 | 2.18 | 207.3 | 219 | -5.34 | 267 | - | - |
| *A. nichofii* | 153.2 | 139.3 | 9.98 | 577.8 | 573 | 0.84 | 609.2 | 685.8 | -11.17 |
| *G. micrura* | 96.1 | 104 | -7.60 | 294 | 386.6 | -23.95 | 475.5 | 556 | -14.48 |
| *P. Motoro* | 228.4 | 213.2 | 7.13 | 370.6 | 401 | -7.58 | 674.8 | 702 | -3.87 |
| *H. imbricata* | 380.9 | 411.9 | -7.53 | 663.4 | 789 | -15.92 | 1088.175 | 1281 | -15.05 |
| *R. clavata* | 241.4 | 251.9 | -4.17 | 577.6 | - | - | 1063 | 1201 | -11.49 |

**Figure S2:**
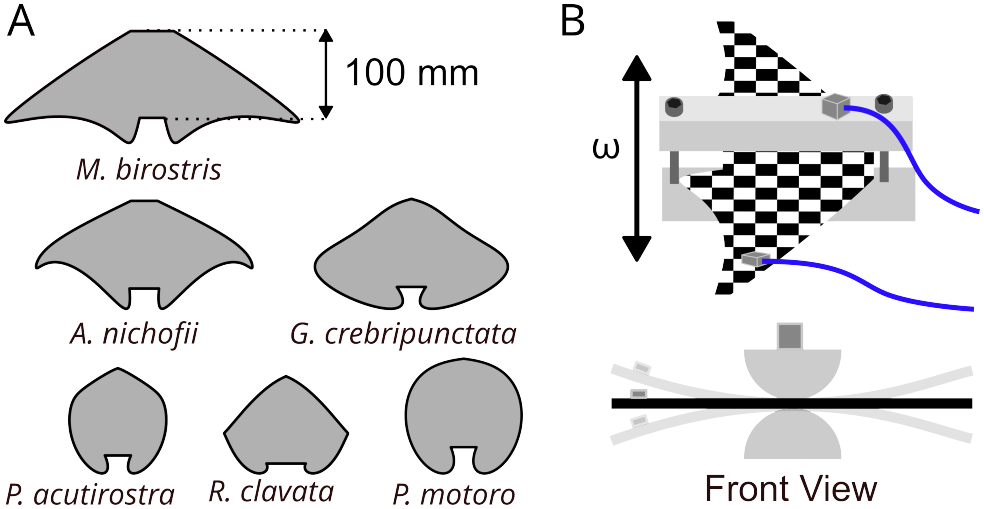
Experimental methods. (A) Acrylic plate models, (B) Knife edge fixture with accelerometer locations.

### Additional mode shapes

**Figure S3:**
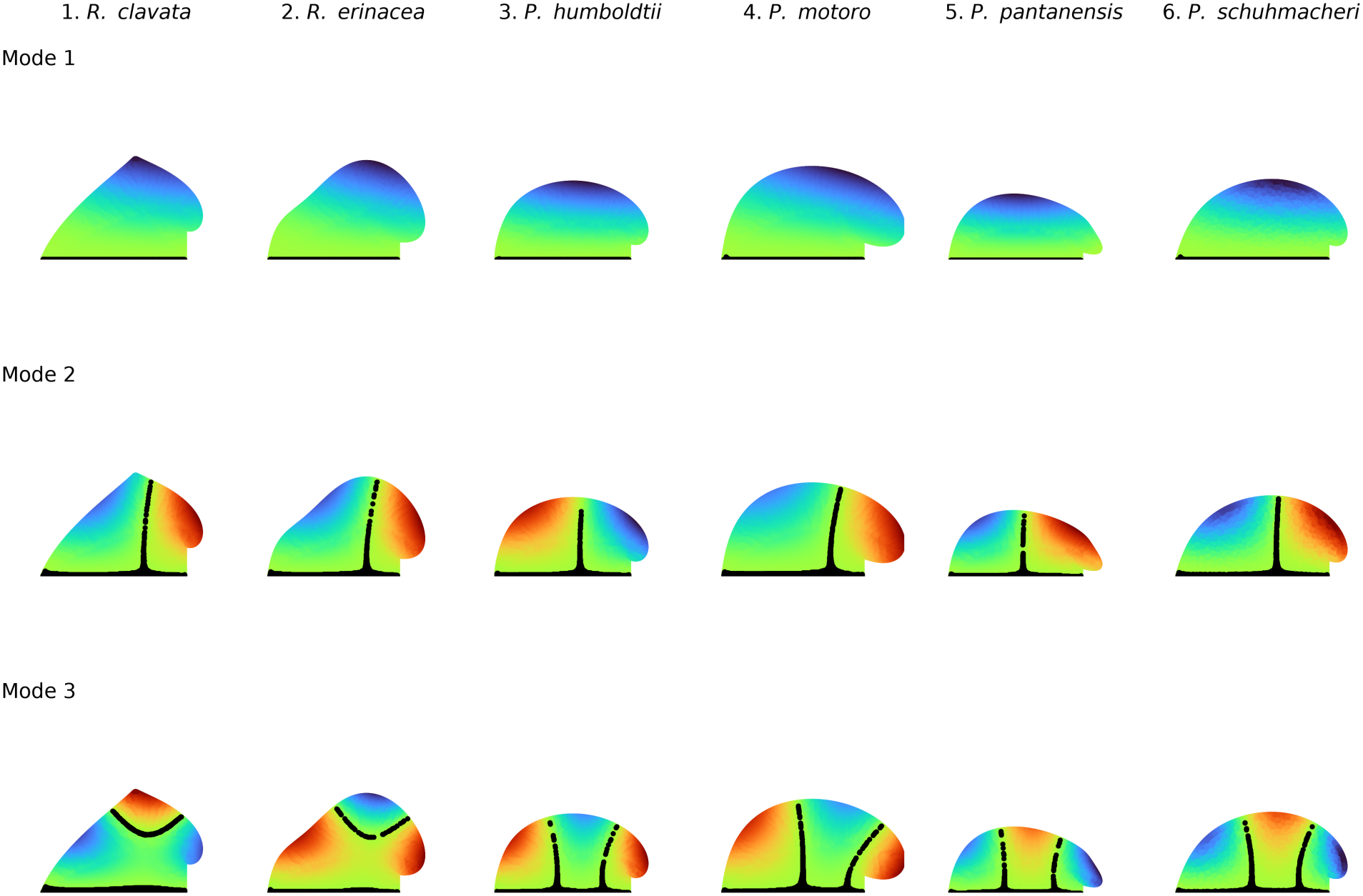
First three modes shapes. Finite Element mode shapes scaled from −1 to 1, where black dots are nodelines. The species in depicted are; 1. *Raja clavata*, 2. *Raja erinaca*, 3. Potamotrygon humboltii, 4. Potamotrygon motoro, 5. Potamotrygon pantanensis, 6. Potamotrygon schuhmacheri.

**Figure S4:**
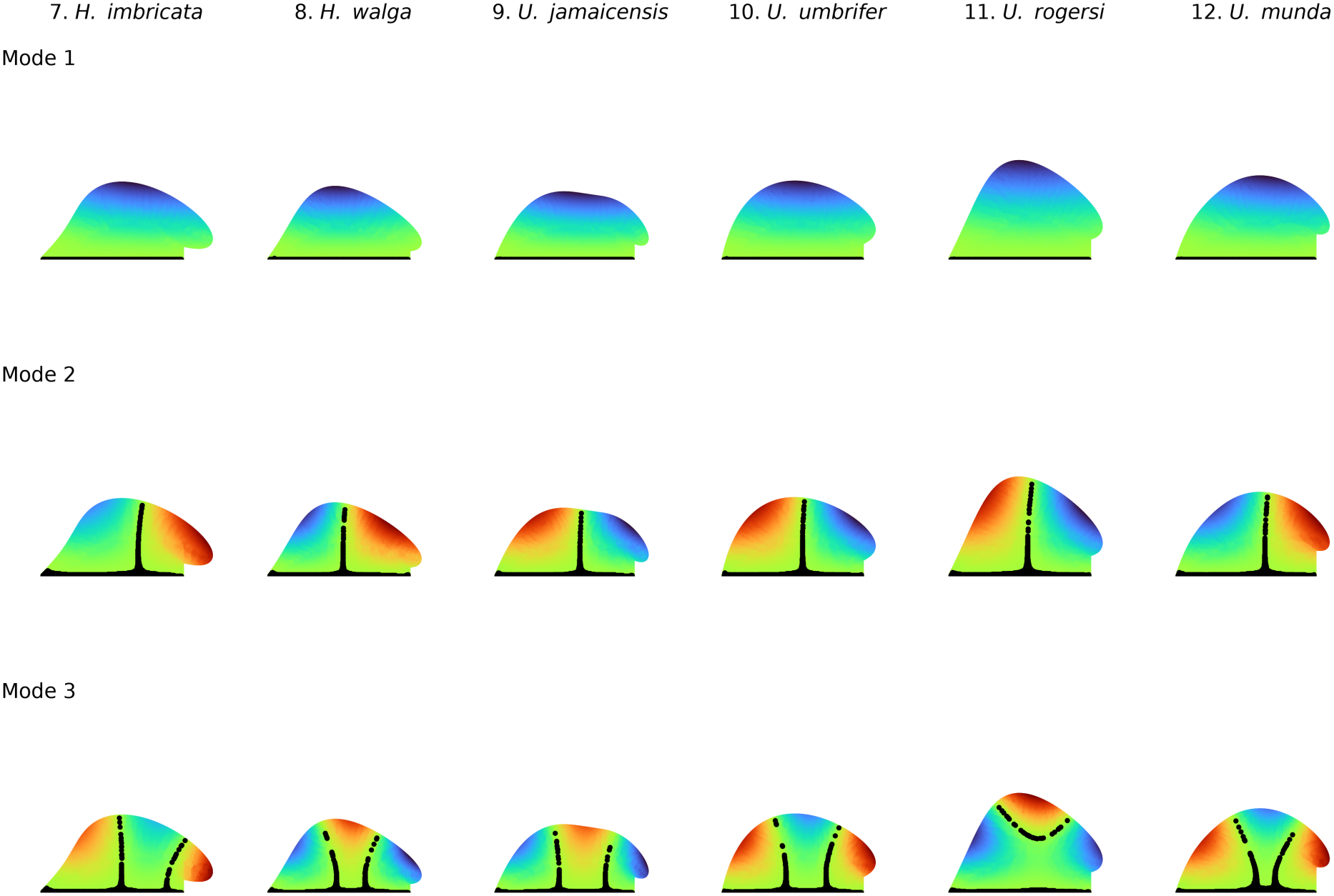
First three modes shapes. Finite Element mode shapes scaled from −1 to 1, where black dots are nodelines. The species in depicted are; 7. Himantura imbricata, 8. Himantura walga, 9. Urobatis jamaicensis, 10. Urolophus umbrifer, 11. Urolophus rogersi, 12. Uromtrygon Munda

**Figure S5:**
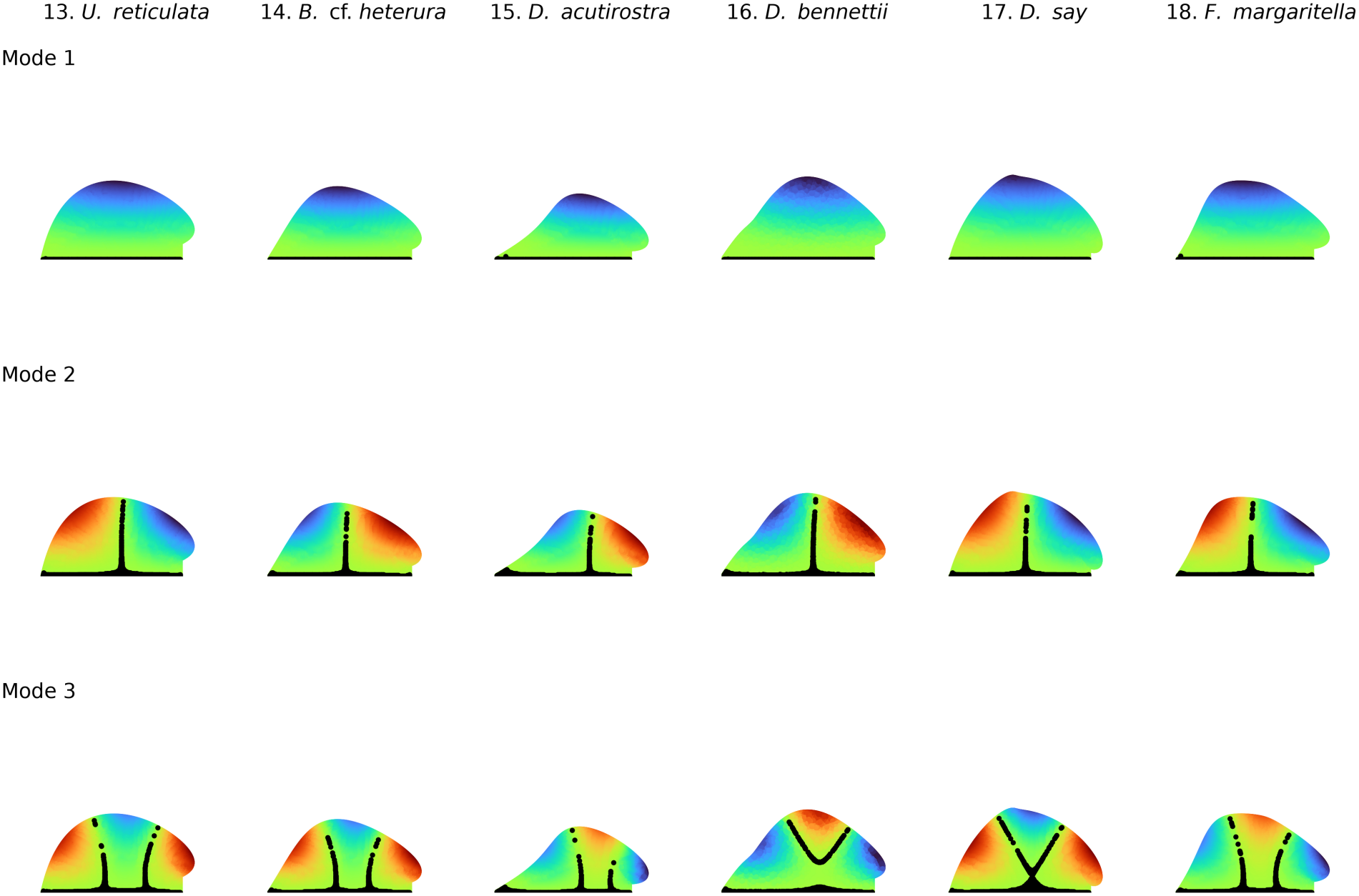
First three modes shapes. Finite Element mode shapes scaled from −1 to 1, where black dots are nodelines. The species in depicted are; 13. Urotrygon reticulata, 14. Brefitrygon cf. heterura, 15. Dasyatis acutirostra, 16. Dasyatis Bennitii, 17. Dasyatis say, 18. Fontitrygon Margaritella.

**Figure S6:**
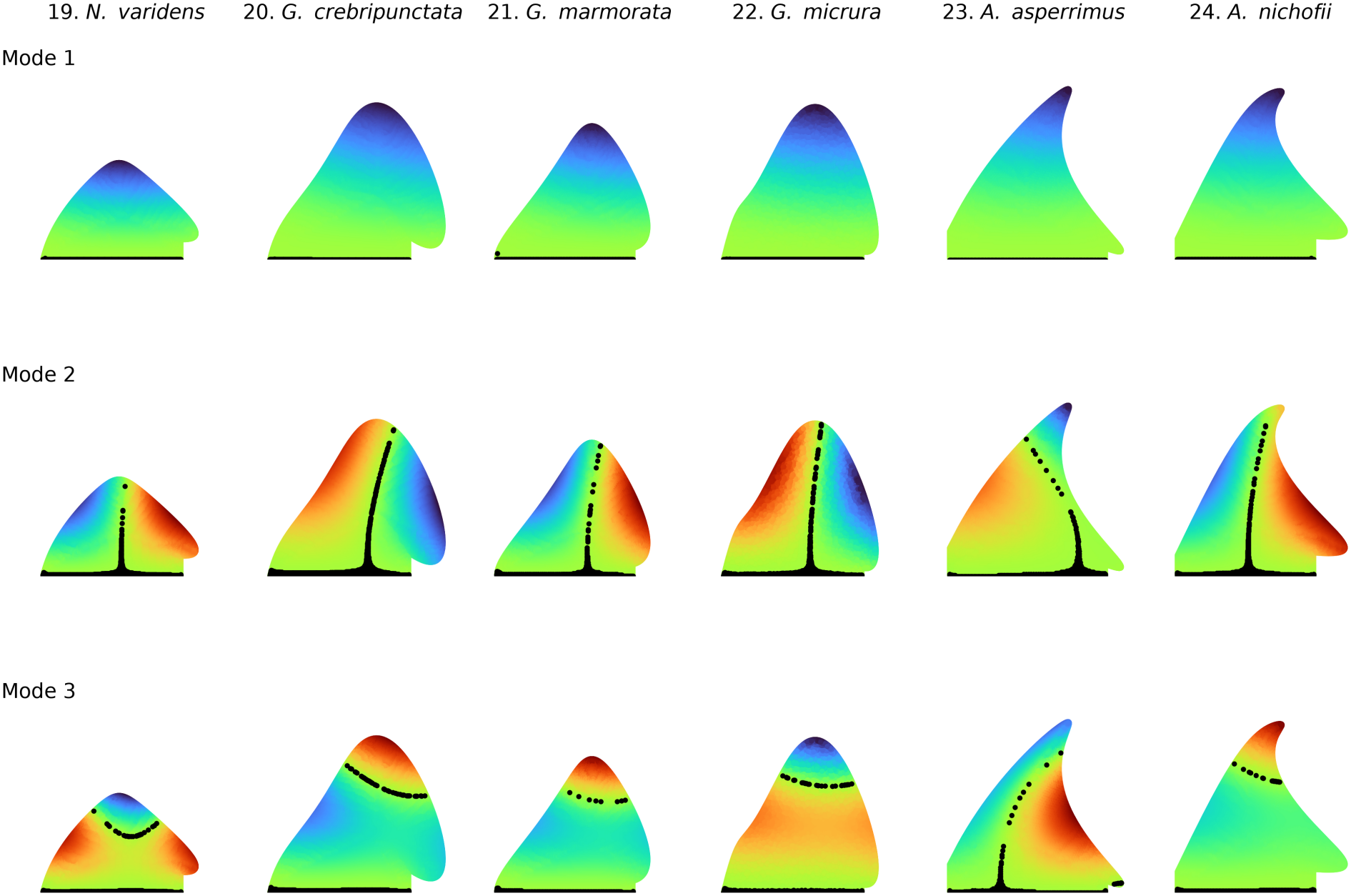
First three modes shapes. Finite Element mode shapes scaled from −1 to 1, where black dots are nodelines. The species in depicted are; 19. Neotrygon varidens, 20. Gymnura crebripunctata, 21. Gymnura marmorata, 22. Gymnura micrura, 23. Aetomylaeus asperrimus, 24. Aetomylaeus nichoffii.

**Figure S7:**
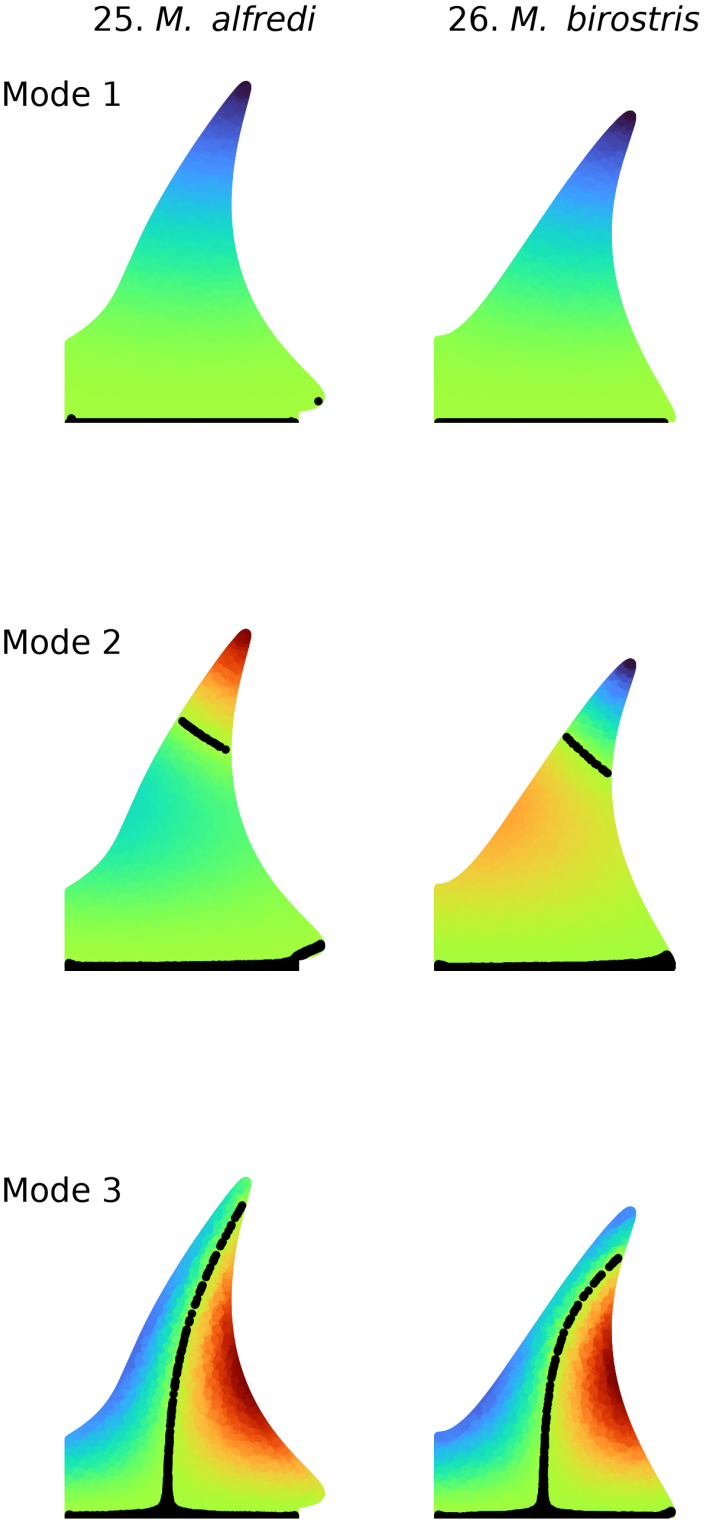
First three modes shapes. Finite Element mode shapes scaled from −1 to 1, where black dots are nodelines. The species in depicted are; 25. Mobula alfredi, 26. Mobula birostris.

